# Twisted beech (*Fagus sylvatica* L. var. *tortuosa* Pépin) does not form a distinct genetic lineage and shows no evidence of inter-site clonal propagation

**DOI:** 10.64898/2026.12.08.772320

**Authors:** J. Bonnier, I. Lesur Kupin, G. Le Provost, E. Guichoux, I. Scotti, C. Lenne, S. du Puy, D. Rabate, L. Opgenoorth, M. Leberecht, J. Bierne, L. Paradis, B. Musch, N. Bierne, C. Plomion, L. Duvaux

## Abstract

The twisted beech (*Fagus sylvatica* var. *tortuosa* Pépin) is a rare architectural form of the European beech, characterised by contorted stems and a low, tangled crown. It occurs as scattered individuals throughout Europe and in a few dense stands; several are located near historical monastic sites. Its genetic status and unusual distribution raise two-long standing questions: (i) do twisted beeches form genetically distinct lineages, or does the twisted morphotype represent a polymorphism within wild beech populations? (ii) do their local concentrations result from deliberate clonal propagation by human beings or from natural processes? We addressed both questions by genotyping 869 beech trees from the emblematic population of Verzy in northeastern France and four other localities (Saint-Gengoux-de-Scissé, the Clermont-Ferrand area and Sionne in France as well as the Süntel Hills in Germany). We used a panel of 40 SNP markers developed specifically for European beech in this study and selected for their ability to discriminate among geographic origins. These markers enabled us to characterise population genetic structure, test for differentiation between morphotypes, identify clones within and among sites, and describe the spatial pattern of clonality at Verzy. As a result, sympatric twisted and wild beeches were genetically indistinguishable at the examined markers : genetic differentiation between morphotypes was negligible and an order of magnitude lower than the weak differentiation among localities. Individual heterozygosity also did not differ between morphotypes. Clonality was detected but exclusively within populations: 74 clonal groups, largely restricted to the twisted form, were spatially clustered within stands in the Verzy forest (median spread 6.7 m at Verzy, with few long distance events), and no clonal genotype was shared between localities. These results provide no support for distinct genetic lineages or inter-site clonal propagation mediated by humans. They instead support the interpretation that the twisted architecture represents a genetic polymorphism segregating within otherwise ordinary wild beech populations. The striking local abundance of twisted trees therefore remains to be explained, and implies locally high frequencies of the underlying mutation. Vegetative propagation through natural layering contributes to the formation and persistence of these dense stands but to a limited extent. The few clonal groups extending over hundreds of metres within the Verzy forest are more consistent with human-mediated movement of plant material within the site, although our data cannot establish when such movements occurred.

## 1. Introduction

The twisted beech, *Fagus sylvatica* L. var. *tortuosa* Pépin, is a morphological form of the European beech, formally described as an infraspecific variety by Pépin in 1861 (Pépin, 1861). It is characterised by a contorted, often divided trunk, an erect or prostrate habit, and a low parasol-shaped crown formed by twisted, entwined branches (Blaise et al., 2004; Portevin, 1939; Thiébaut et al., 1993) (Figure 1.). Vegetative and reproductive organs, leaves, buds, flowers, and fruits are otherwise indistinguishable from those of wild-type beech, although twisted beeches have been reported to exhibit later and less synchronous leaf flushing (Druelle, 1996; Thiébaut et al., 1993). The geographical distribution of the twisted beech across Western Europe is patchy and discontinuous. Scattered, isolated individuals have been reported from numerous localities in France and Europe, but dense stands in which it co-occurs with wild-type beech at high local frequency are known from only a handful of localities (Démesure et al., 1995; Parent, 2006; Portevin, 1939). Historically known dense local concentrations of twisted beeches are restricted to a small number of sites: (i) in France, the Verzy forest near Reims, (ii) in Germany in the Süntel mountains, and (iii) in Sweden in the Dalby-Söderskogs reserve (Démesure et al., 1995; Parent, 2006). These three stands are the only ones large enough to be regarded as self-reproducing, or “functional”, populations, and together they are estimated to hold on the order of 1,500 twisted trees: more than 800 at Verzy, more than 330 in the Süntel and about 300 in Skåne (Parent, 2006). In none of them the variety forms a pure stand. Twisted trees always grow intermixed with wild-type *F. sylvatica*, and exhibit variation in the degree of stem and branch contortion (Gallois et al., 1998; Parent, 2006).

**Figure 1.**
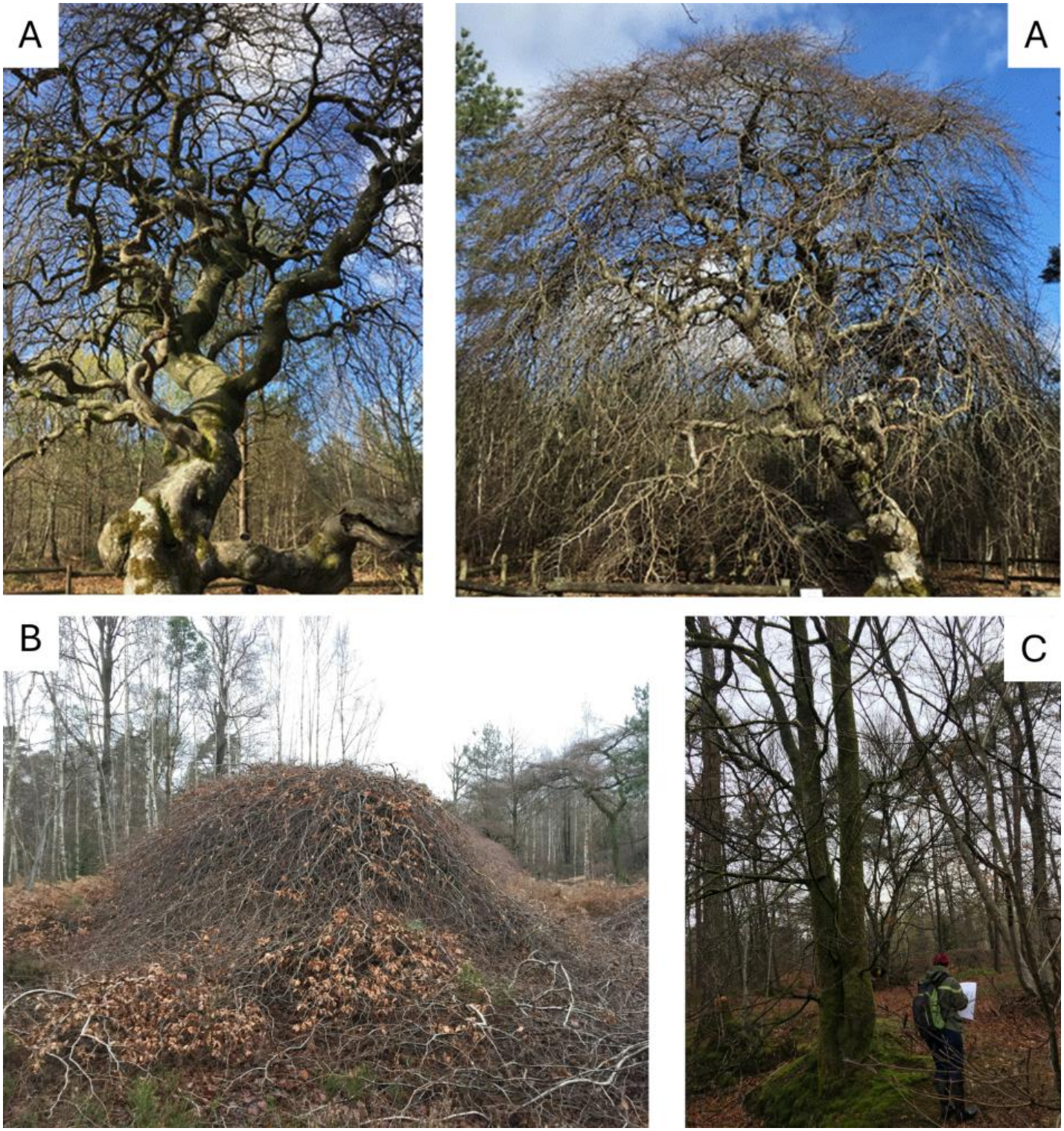
Growth patterns of beech trees in Verzy: (A) an old tree and (B) a younger tree displaying the twisted morphotype; (C) a tree displaying the wild-type morphotype. Photographs © Christophe Plomion.

An intriguing feature of this patchy distribution is that important concentrations of twisted beeches frequently occur close to historical religious sites. At Verzy, the trees stand near the abbey of Saint-Basle, and historical records suggest that they were already noticed by monastic communities by the sixth century (Portevin, 1939). In Skåne, the Augustinian cloister of Dalby, founded in the twelfth century, has been linked to the Trollskogen reserve, where the twisted beeches are reported to have been protected first by the monastic community and later by local inhabitants (Sgard, 1991). The third historical stand has a different and better documented history of human impact: the Süntel population was systematically felled in 1843, and the present stands are remnants of that destruction (Blaise et al., 2004). This recurrent geographical association between dense twisted-beech populations and monastic settlements has long fuelled the hypothesis that the variety could have been propagated, planted, or otherwise favoured by religious communities. Historical records provide no direct support for long-distance movement between the stands: every documented transfer of twisted beeches has remained regional, and no evidence has been found that any one of the three populations originated from another (Parent, 2006). Whether the dense stands owe their existence to human propagation therefore remains an open question, and one that is accessible to genetic rather than archival evidence.

Detailed morphological and architectural comparisons between twisted and wild-type beeches have revealed that the production of long and short shoots, and the rythm of vegetative development are broadly similar in both forms (Thiébaut et al., 1993). The main difference lies in the regulation of stem rectification: in wild-type beech, the sinuosities present during shoot elongation are progressively attenuated and stems are straightened during the first years of development, producing a strict hierarchy of axes from the trunk to the periphery of the crown (Thiébaut et al., 1993). In the twisted beech, this corrective regulation is absent. Stems remain sinuous, lateral axes re-erect themselves, and the crown develops through repeated reiterations, so that the architecture is composed of multiple morphogenetic sequences rather than a single one (Thiébaut et al., 1993). This architectural divergence is not the expression of a degenerative or maladaptive form. A five-year nursery study (plantation in December 2017, observation in March 2023, unpublished) of 486 maternal progeny collected after open pollination of 20 Verzy twisted mother trees in 2017 showed that seed quality, germination rate and annual survival were comparable to published values for wild-type beech, and that ca. 25% of the progeny displayed a clear twisted morphotype after five years of plantation, with the morphotype emerging progressively from the second year of development onward (as described by Thiébaut et al., 1998). The trait is therefore both genetically inherited and revealed only as the architectural identity of the tree becomes established. Comparable contorted-stem morphotypes have also been described in numerous unrelated species, including *Salix babylonica* f. *tortuosa*, *Morus alba* var. *tortuosa*, *Prunus mume* var. *tortuosa* and *Corylus avellana* f. *contorta*; where their inheritance has been studied, they behave as single-gene traits, dominant or recessive depending on the species, and they have been linked in some cases to disturbances of geotropic growth, hormone distribution and vascular bundle organisation (Zheng et al., 2018).

The genetic basis of the twisted morphotype has been investigated since the early 1990s. The first study used twelve polymorphic allozyme loci and a paired sampling design, in which each twisted tree was matched with a neighbouring wild-type tree, across Verzy, Süntel and Dalby-Söderskogs (Démesure et al., 1995). Every allozyme detected in wild-type beech was also present in the twisted form, whereas beech species from outside Europe carried additional, distinct alleles. Genetic distances and a discriminant analysis grouped the six subpopulations strictly by locality rather than by morphotype. These results supported the hypothesis of the twisted form as a variety rather than a species (Blaise et al., 2004; Démesure et al., 1995). An independent study based on RAPD markers reached a close conclusion on the hierarchy of variation, the two morphotypes from one locality being more similar to each other than the same morphotype sampled at two localities (Gallois et al., 1998). The authors also reported some discrimination between the varieties with their marker set and raised the possibility of a transmissible causal agent. Further evidence comes from the morphology of reversion: among more than 300 twisted beeches examined at Verzy, three were found to bear a stable, normally developed branch displaying the wild-type architecture, so-called revertants (Figure 2.). The occurrence of such revertants, at a frequency on the order of 10⁻² per specimen, together with the somatic nature of the reverting cell, was interpreted as evidence that the twisted architecture is the expression of a single mutation with a pleiotropic morphogenetic effect arising in an apical meristem (Druelle et al., 1993).

**Figure 2.**
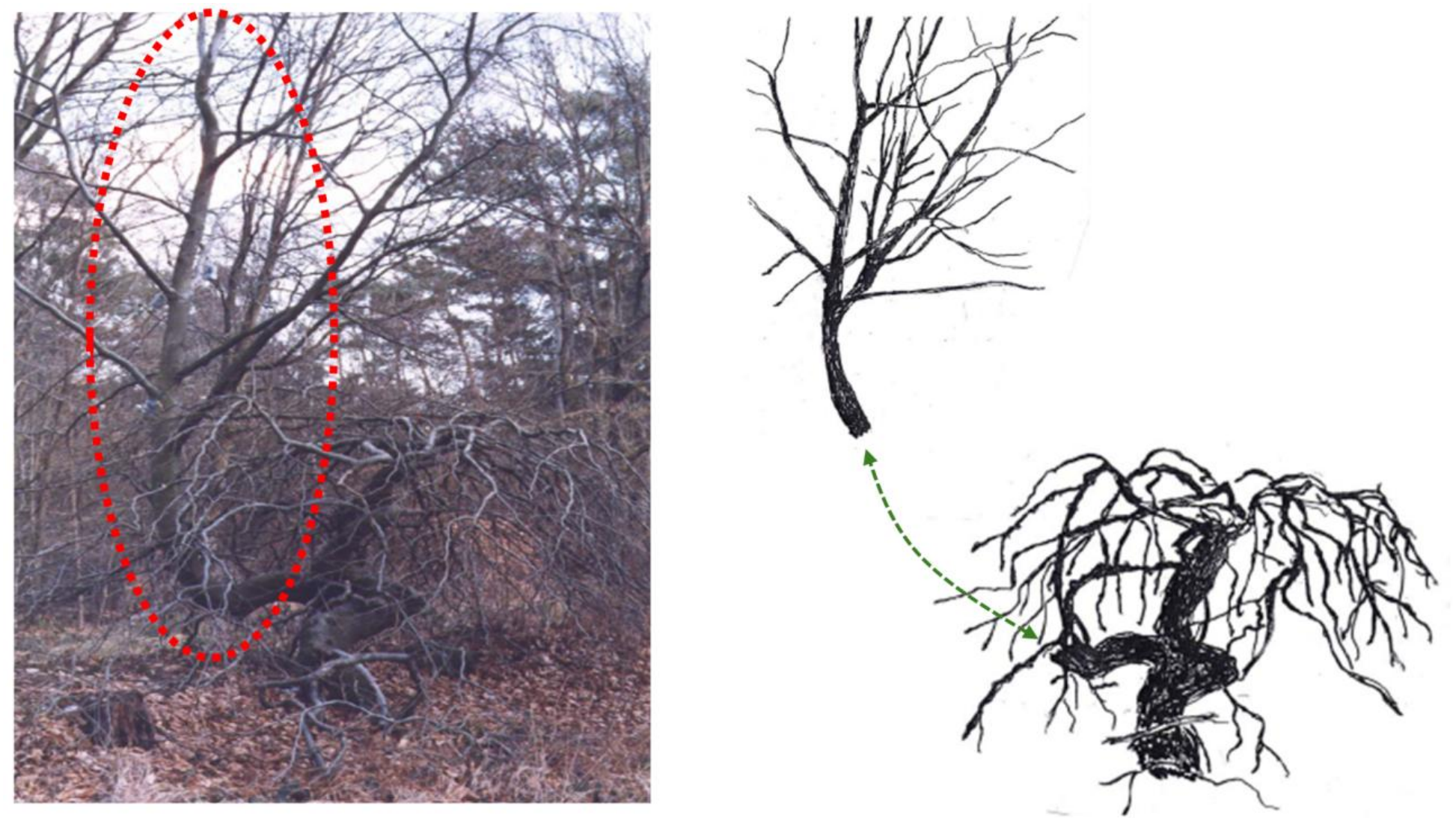
Revertant: a twisted beech showing a reversion to the normal growth morphotype on a lower branch (circled in red in the left panel). Photograph and drawing © Jacques Bierne.

Although informative, these earlier studies leave two central questions unresolved. The twelve allozyme loci of Démesure et al. (1995) provide only limited resolution to detect fine-scale population structure, identify clonal relationships, or distinguish recent translocations from *in situ* propagation. As a result, two long-standing questions about the origin and the spread of the twisted morphotype at Verzy have never been formally tested with more resolutive genetic markers: (i) do twisted beeches form genetically distinct lineages, or does the twisted morphotype represent a polymorphism within wild beech populations? (ii) do their local concentrations result from deliberate clonal propagation by religious communities or from natural processes? To address these questions, we genotyped 869 beech trees from Verzy and four reference stands across France and Germany at 40 SNPs developed and validated specifically for this species. We used the resulting genotypes to (a) characterise the genetic structure of the sampled populations and test for morphotype-based differentiation, (b) detect groups of clones at the intra- and inter-locality scale, (c) document the spatial signature of vegetative propagation through natural layering, (d) assess fine-scale spatial genetic structure at Verzy, and (e) reconstruct sibship and parentage at Verzy and Saint-Gengoux-de-Scissé to test whether both morphotypes occur within full-sib families.

## 2. Material and methods

### 2.1. Plant material and sampling design

Beech trees were sampled from five localities in France and Germany (Figure 3.). The two main twisted beech French populations were Verzy (Marne) and Saint-Gengoux-de-Scissé (Saône-et-Loire), a newly discovered mutant population comprising a large number of individuals. Three smaller reference stands were sampled in the vicinity of Clermont-Ferrand (Auvergne), Sionne (Vosges) and Süntel in Germany (lower Saxony). At Verzy, more than 800 twisted individuals coexist with wild-type beech over approximately 30 ha (Thiébaut et al., 1993). The trees stand near the abbey of Saint-Basle, and historical records suggest that they were already noted by monastic communities by the sixth century (Portevin, 1939). The Süntel population was systematically felled in 1843 and the present stands are remnants of that destruction (Blaise et al., 2004). Two smaller French localities were included as geographically distant reference points. In the Vosges, a single station is known in the Bois de Coussey near Sionne (Parent, 2006). In Auvergne, twisted beeches were reported near Clermont-Ferrand and were described as holding roughly 80 to 100 trees of several size classes, interpreted as at least three generations, and were presented as a fourth biggest European station (Blaise et al., 2004; Parent, 2006). Stand structure, accompanying tree species and any history of human occupation are documented in detail only for Verzy and Süntel; for the smaller stands, the available sources report little more than the number of trees and their immediate setting.

**Figure 3.**
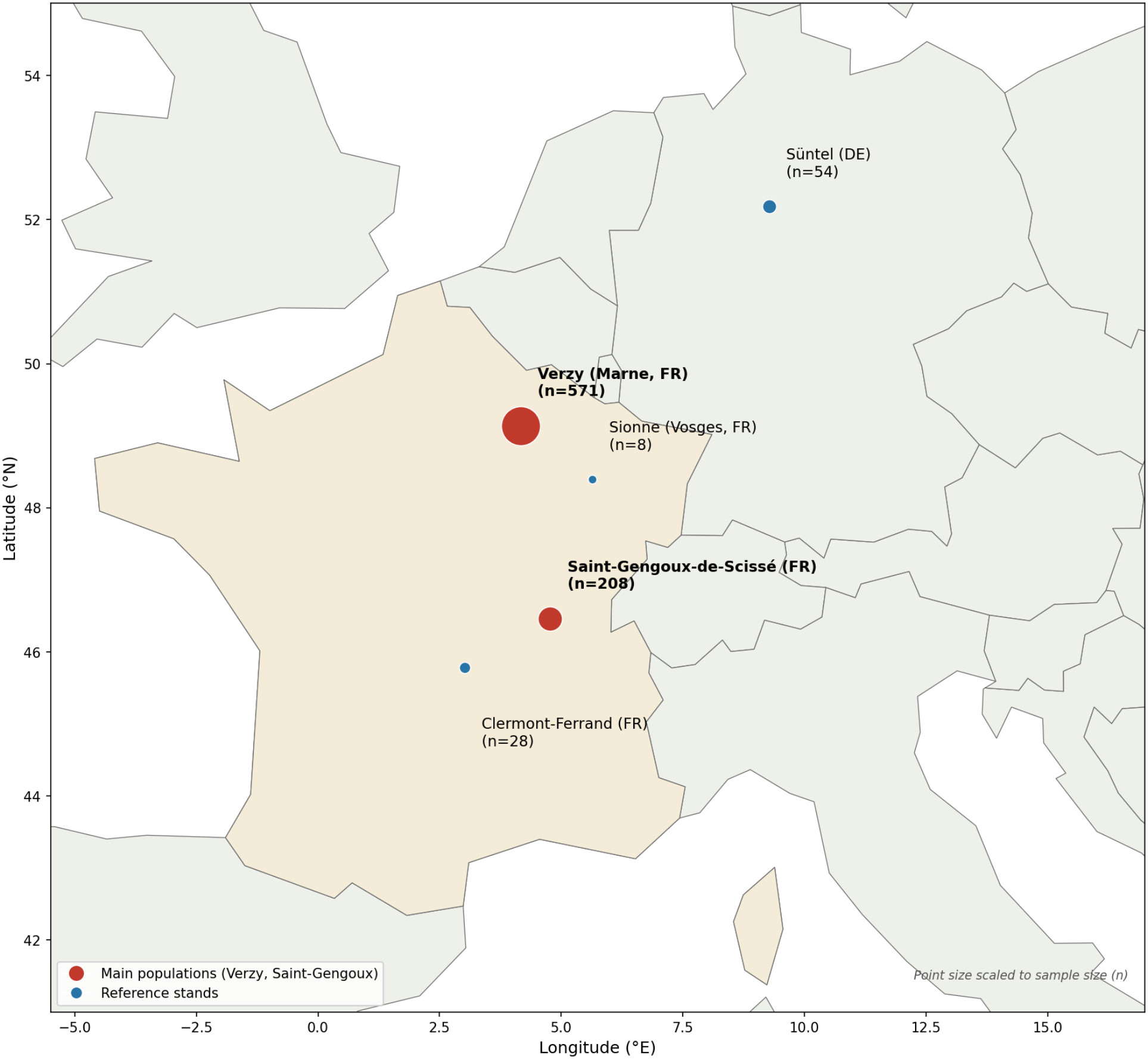
Geographic distribution of the five sampling localities included in the SNP genotyping dataset. Locations of the five populations sampled for the 40-SNP MassARRAYgenotyping panel. Red circles indicate the two main populations sampled in France: Verzy (Marne; n = 571 individuals) and Saint-Gengoux-de-Scissé (Saône-et-Loire; n = 208 individuals). Blue circles indicate three smaller reference stands used for comparative purposes: Sionne (Vosges, France; n = 8), the Clermont-Ferrand area (Orcine/Nébouzat, Puy-de-Dôme, France; n = 28), and the Süntel region (Lower Saxony, Germany; n = 54). Circle size is scaled to sample size (n) at each locality.

In each locality, both morphotypes were sampled trees displaying the typical twisted architecture (“mutant”) and individuals with the wild-type (“wild”). A small set of reverting trees, bearing both morphotypes on the same individual (n=6), was sampled twice on the same tree (once on the twisted part, once on the wild-type part) during two successive field campaigns in Verzy. Tree positions were recorded in the two main localities (Verzy and Saint-Gengoux-de-Scissé). Coordinates are given in the Lambert 93 projection (EPSG:2154), so that distances between trees are expressed directly in metres. In total, 953 samples were collected in 918 individuals. From this raw dataset, 49 individuals were excluded for various reasons: genotype not available, individuals with ambiguous identity (*e.g*. dubious labelling), individuals with ambiguous plate positions in the genotyping data. Together with the exclusion of low-quality samples described below, the final dataset retained for population genetic analyses consisted of 869 individuals.

### 2.2. SNP discovery and screening

The objective was to develop a set of informative polymorphic markers for assessing genetic structure and multilocus identity, rather than to provide an exhaustive representation of genomic variation. SNPs were identified from the RNA-seq data available for six Verzy twisted trees at the time of the study. When applicable, two replicates were collected from each reverting tree, corresponding to the twisted branch and the reverted branch. Sequencing reads were mapped against a concatenated genomic reference assembly consisting of the *Fagus sylvatica* nuclear genome (version 2, an earlier, unpublished version of the genome subsequently published by Clément et al., 2026) and the chloroplast genome (Mader et al., 2019), using the TMAP software with default options (Homer, 2011). As version 3 of the nuclear genome was not yet available at the time of our analyses, we deposited version 2 in the Recherche.data.gouv repository to ensure reproducibility. Candidate SNPs were restricted to single-copy genomic regions of beech and to a set of one-to-one orthologous single-copy oak exons (Plomion et al., 2018). This restriction was applied to maximise genotyping reliability, since reads originating from paralogous or repeated sequences align ambiguously and can generate spurious heterozygous calls. Candidates were then intersected with an independent SNP dataset of 151 beech individuals sampled across six plots along an altitudinal gradient (Modica et al., 2024): a candidate was retained only if the same SNP was present in that dataset, in Hardy-Weinberg equilibrium (P > 0.01) and with a MAF > 0.2. Among the retained SNPs, 160 were classified as high-priority candidates for MassARRAYgenotyping (MAF>0.4) in the Verzy RNA-seq dataset since they were most likely to be genotyped successfully according to the manufacturer’s probe design predictions. The design algorithm then assembled four plexes of 40 SNPs, accommodating 148 of these 160, constrained by the mutual compatibility of the amplification and extension primers.

### 2.3. Selection of the final 40 SNPs and large-scale genotyping

The 160 high-priority SNPs were first evaluated on a screening panel of 95 individuals, comprising both twisted and wild-type trees from four of the five localities (Verzy, Saint-Gengoux-de-Scissé, Süntel and Sionne). Raw MassARRAYintensities were processed both with Typer 3.0 clustering software (Agena Bioscience), with manual curation of cluster shapes, and with the alternative algorithm ViCLust (Bouteiller et al., 2018). After quality filtering (SNP call rate > 70% and MAF > 0.1), 103 SNPs were retained for downstream evaluation. From this filtered SNP set, 40 SNPs were selected for large-scale genotyping based on three criteria: balanced allele frequencies, high genotyping call rates, and no evidence of multiple gene copies. Minor allele frequencies (MAFs) were assessed separately in the full screening panel and among the Verzy trees, with SNPs considered eligible only if they met the MAF threshold in either dataset. The final set of SNPs was made of 35 SNPs with MAF ≥ 0.3 and per-SNP coverage ≥ 90%, and five additional SNPs with MAF ≥ 0.15 and per-SNP coverage ≥ 85%. The selected markers provided broad genomic coverage, being distributed across all chromosomes and throughout their lengths.

SNPs calling was processed as described above, with manual review of cluster shapes. Quality control included two complementary metrics: SNPs call rate (proportion of individuals successfully genotyped for a given SNP) and sample call rate (proportion of SNPs successfully genotyped for a given sample). Forty-three replicates (32 technical replicates and 11 biological replicates sampled on two consecutive field campaigns) were used to assess reproducibility; within biological and technical replicates, the sample with the highest call rate was retained. Samples with a call rate ≤ 95%, with dubious identity, and with uncertain well position in the genotyping 384-well plates were excluded from the analysis, yielding a final dataset of 869 high-quality genotyped samples. The informativeness of the final 40-SNP panel was also assessed by computing, per locus and cumulatively, the polymorphic information content (PIC), the probability of identity for unrelated individuals P(ID) and the probability of identity for full sibs, P(ID)sib (Waits et al., 2001).

### 2.4. Population genetic analyses

All downstream analyses were performed in R V.4.2.2 (R Core Team, 2023). Genetic structure was characterised using principal-component analysis (PCA), implemented in adegenet (Jombart, 2008). PCA was performed at three nested levels: (i) on all individuals of both morphotype in all populations, including all retained replicate-filtered individuals; (ii) on Verzy and Saint-Gengoux populations only, excluding clones, to refine the comparison between the two largest stands; and (iii) on the Verzy populations only, excluding clones, to test for morphotype-based differentiation within the main population. Pairwise FST values were computed between morphotypes, between populations, and between population × morphotype combinations using *hierfstat*, with significance assessed by permutation (Goudet, 2005).

Fine-scale spatial genetic structure at Verzy was tested through isolation-by-distance (IBD) analyses, using Mantel tests (Mantel, 1967; Wright, 1943) between the matrix of raw genetic distances and the matrix of geographical distances derived from GPS coordinates of the sampled trees. Mantel tests were performed on the full Verzy dataset (clones excluded) and separately on the wild-type and twisted subsets. Linear and log-transformed distances were both used to visualise the relationship. Geographic distances were computed as Euclidean distances between the Lambert 93 coordinates of the trees, and genetic distances as Euclidean distances between individual allele-count vectors. Mantel tests were computed with vegan (Dixon, 2003) using 999 permutations. Pearson and Spearman correlations were computed with all the 505 individuals for which we got both genetic and geographic data, clone excluded.

Clonal groups were identified across the whole dataset, with all five localities analysed jointly, as sets of trees with identical genotypes (zero pairwise genetic distance). The geographical distribution of clone-group members was mapped at Verzy and Saint-Gengoux-de-Scissé, the two localities with individual coordinates. For the other three sites, clonal groups were characterised by their size and composition but not by their spatial spread. The geographical distribution of individuals was examined to distinguish between short-distance clonal propagation and long-distance clonal dispersal. The distribution of pairwise genetic distances was also examined as a function of morphotype, both including and excluding clones, to look for an overall shift between twisted and wild-type individuals.

Parentage and sibship relationships were reconstructed in the Verzy and SGS plot with COLONY v2.0.7.1 (Jones & Wang, 2010), which infers full-sib, half-sib and parent–offspring relationships by maximum likelihood over all individuals simultaneously (clones excluded), including unsampled parental individuals. Because all sampled trees were co-occurring adults with no known age structure, both sexes were treated as polygamous and every tree was entered as an offspring. Analyses used the full-likelihood method (FL). Full-sib dyads were retained at a posterior probability ≥ 0.8; full settings and the COLONY project files are given in the code repository for traceability. Given the absence of age structure, inferred parent-offspring links are interpreted as kinship categories rather than as literal generational relationships.

## 3. Results

### 3.1. Informativeness of the 40-SNP panel and individual heterozygosity

The 40 SNPs retained for large-scale genotyping were informative across the whole sample set. MAF were high and tightly distributed in every locality and in both phenotypic classes (Supplementary file, Fig. S1), consistent with the selection criteria applied during the screening step (35 SNPs with MAF >= 0.3 and 5 SNPs with MAF >= 0.15). Among localities, the MAF distributions of Verzy (n = 571), Saint-Gengoux-de-Scissé (n = 208), Clermont-Ferrand (n = 28) and Süntel (n = 54) were similar. However, Sionne (n = 8) showed a wider MAF dispersion, as expected from its very small sample size.

Per-individual heterozygosity, computed as the proportion of heterozygous loci among the 40 SNPs, formed a single, continuous and roughly symmetrical distribution (Supplementary file, Fig. S2). No bimodality or systematic difference in heterozygosity between morphotypes was observed, providing no evidence for genetically distinct pools corresponding to the two morphotypes. Individuals falling below the 2.5% quantile and above the 97.5% quantile included both twisted and wild beech trees, and individuals originating from several localities (Verzy, Saint-Gengoux-de-Scissé, Clermont-Ferrand and Süntel), with no enrichment of either morphotype at either extreme. The panel was highly informative (mean PIC = 0.35), with cumulative probabilities of identity of ∼10⁻¹⁶ for unrelated individuals and ∼5×10⁻⁹ for full sibs. These values indicate that identical multilocus genotypes are extremely unlikely to arise by chance.

### 3.2. No evidence of genome-wide differentiation between morphotype and weak geographic structure

Principal-component analysis (PCA) carried out on all populations and both morphotypes revealed no separation between twisted and wild beech individuals (Figure 4). The two phenotypic classes formed a single overlapping cloud on the first four principal components, and their centroids were nearly coincident. The corresponding Weir & Cockerham *F*_ST_ between morphotypes was 0.0032, i.e. presenting value in the same range as typically reported among European beech stands (*F*_ST_ = 0.0010, (CI): 0.0008– 0.0013, median 0.0011; Modica et al., 2024) and the SNP-wise *F*_ST_ distribution was unimodal and centred close to zero (range −0.0018 to 0.0342), with no locus showing marked differentiation between morphotypes.

**Figure 4.**
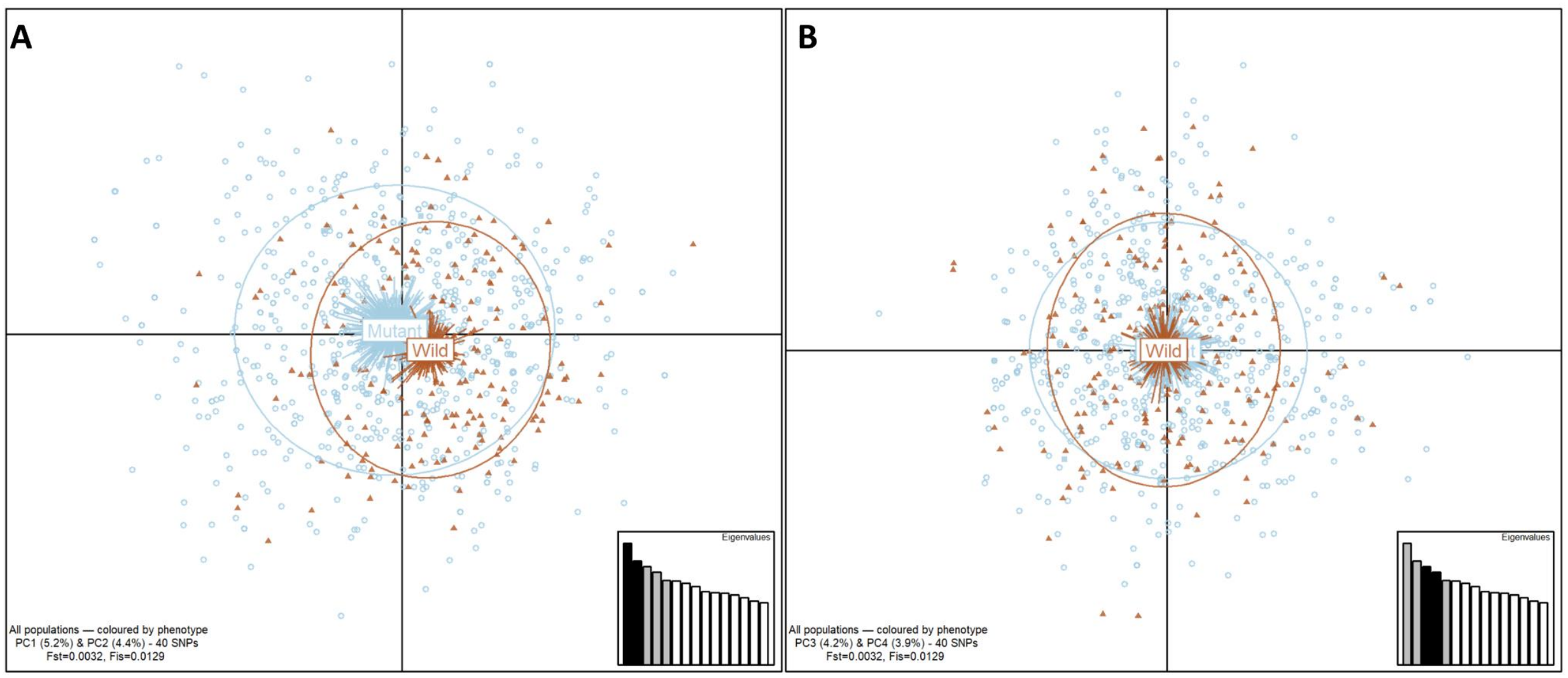
Principal-component analysis across all populations and both morphotypes. Projection of individuals on principal components 1-2 (A), and 3-4 (B). Individuals are coloured by morphotype (mutant, wild). Ellipses link individuals of a same group to their centroid; the inset barplots show the eigenvalues of the corresponding principal components, with the plotted axes highlighted.

The same pattern was observed at two finer nested levels: in Verzy and Saint-Gengoux-de-Scissé analysed jointly, with clones excluded, and in Verzy alone, with clones excluded. In both cases, regular eigenvalue decay indicated the absence of any dominant axis of structure, twisted and wild beech individuals being fully intermingled on all of them (Supplementary files, Fig. S3).

In contrast to the morphotype, sampling localities showed a detectable genetic signature. When individuals were coloured by locality rather than by morphotype, the PCA on all populations resolved a partial separation of the five stands (Supplementary files, Fig. S4.A), and the locality-based *F*_ST_ reached 0.0197 (SNP-wise range −0.0013 to 0.0657), roughly six times the morphotype-based value obtained on the same dataset. Combining locality and morphotype into a single grouping factor did not increase differentiation beyond that explained by locality alone: FST reached 0.0181 across all populations (Supplementary files, Fig. S4.B).

The distribution of pairwise genetic distances computed within each phenotypic class provided an independent, PCA-free view of the same pattern (Supplementary files, Fig. S5). When all individuals were retained, the twisted subset displayed a marked cluster of pairs at, or very close to, zero genetic distance, corresponding to individuals sharing identical multi-locus genotypes; the wild-type subset showed only a single such pair, and no comparable cluster. Once these clonal individuals were removed from both subsets, the two distributions became closely superimposable across the whole range of distances.

### 3.3. Fine-scale spatial genetic structure and parentage at Verzy and Saint-Gengoux-de-Scissé

Isolation-by-distance was tested at Verzy for individuals with both a genotype (clones excluded) and GPS coordinates (Supplementary files, Fig. S6). Across the roughly 1 100 m spanned by the sampling, the correlation between genetic and geographic distance was extremely weak, regardless of the distance transformation used (Table 1). The same analysis performed separately on each morphotype gave closely matching results (Supplementary files, Fig. S7), with coefficients of the same magnitude in the 71 wild-type and the 434 twisted trees; the lower p-value obtained for twisted trees reflects the much larger number of pairwise comparisons rather than a stronger relationship.

**Table 1.** Isolation-by-distance at Verzy: Mantel correlations between pairwise genetic and geographic distances. Tests were performed at Verzy on individuals with both a genotype (clones excluded) and available GPS coordinates. Three distance transformations were compared on the full dataset: both distances on their original linear scale, geographic distance log-transformed, and both distances log-transformed. The analysis was then repeated separately on each morphotype using the log-transformed scales. Pearson and Spearman correlation coefficients (r) are reported with their permutation-based p-values. P-values significance: **, P < 0.01.

| **Dataset** | **n trees** | **Distance transformation** | **Pearson r** | **Spearman r** |
|---|---|---|---|---|
| All trees | 505 | Both linear | 0.025 | 0.022 |
| All trees | 505 | log(geographic) | 0.040** | 0.022 |
| All trees | 505 | log(both) | 0.042** | 0.022 |
| Wild-type only | 71 | log(both) | 0.042 | 0.031 |
| Twisted only | 434 | log(both) | 0.046** | 0.023 |

At Verzy, COLONY resolved 451 distinct parent pairs among the 505 non-clonal trees, of which only 41 corresponded to families of two or more sampled offspring: 35 pairs, four triplets, one family of four and one of nine trees. The estimated selfing rate was 0.054 (95% CI 0.033–0.074) and the inbreeding coefficient 0.028 (0.017–0.038). Full-sib families were not phenotypically homogeneous. Of the 41 families with two or more offspring, nine (22%) contained both twisted and wild-type siblings. The dyad-level analysis gave the same picture: of the 50 full-sib dyads retained at a posterior probability of at least 0.8, 41 paired two twisted trees, eight (16%) a twisted and a wild-type tree, and one two wild-type trees, a composition matching random pairing of the trees involved (8.7 mixed dyads expected; exact binomial test, p = 1) (Figure 5). Members of a clonal group stood a median 6.7 m apart (n = 83 pairs), whereas full sibs were separated by a median 181.5 m (n = 50) and half-sibs by 213.3 m (n = 247). Half-sibs were significantly closer than random pairs (one-sided Wilcoxon, p = 4.2 × 10⁻⁴), whereas full sibs were not (p = 0.070), despite a shorter median distance.

**Figure 5.**
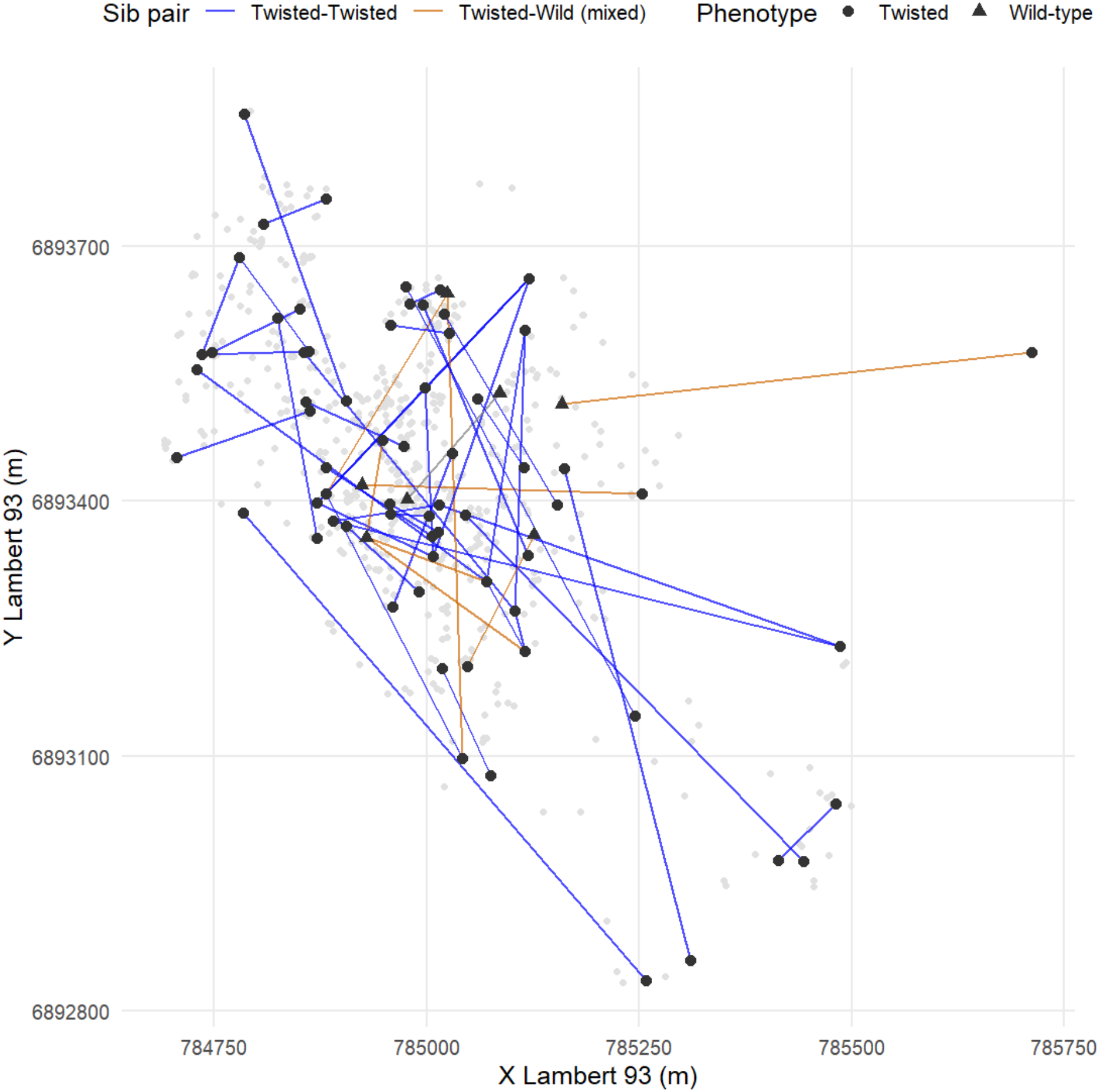
Full-sib network at Verzy. Spatial distribution of the full-sib relationships inferred by COLONY at Verzy (Lambert 93 coordinates, in metres). Each line joins two trees inferred to be full siblings with a posterior probability of at least 0.8, and is coloured according to the phenotypic composition of the pair: blue for two twisted trees, orange for a twisted and a wild-type sibling. Point shape indicates morphotype (circle: twisted; triangle: wild-type). Line length reflects the spatial scale of sib relationships (median 181.5 m).

At Saint-Gengoux-de-Scissé, COLONY inferred 162 parent pairs among the 177 non-clonal trees, but only 15 full-sib families of two or more offspring, all of them pairs. The estimated selfing rate was 0.079 (95% CI 0.038–0.120) and the inbreeding coefficient 0.041 (0.020–0.064). Fewer assigned parents corresponded to sampled trees than at Verzy (19% of fathers and 28% of mothers, against 35% and 38%). Four of the 15 families identified by COLONY with two or more offspring (27%) contained both twisted and wild-type siblings, indicating that the morphotype segregates within families. Nine full-sib dyads reached a posterior probability of 0.8: five paired two twisted trees, two a twisted and a wild-type tree, and two two wild-type trees, a composition compatible with random pairing (exact binomial test on mixed dyads, p = 0.32), although too few dyads were available for a powerful test. Half sibs were separated by a median 219.3 m (n = 82), close to random pairs (237.4 m; one-sided Wilcoxon, p = 0.33).

### 3.4. Clonal structure and its geographic distribution in Verzy and SGS

Screening the matrix of pairwise genetic distances for pairs of trees with identical multi-locus genotypes identified 74 clonal groups among the 869 genotyped trees. These groups involved 174 trees in total (about 20% of the dataset) and were mostly small: 55 groups consisted of a single pair of identical trees, 15 of three trees, one of four, and three of five. Clonal groups were unevenly distributed among localities, being concentrated at Verzy (52 groups) and Saint-Gengoux-de-Scissé (20 groups), with only one at Clermont-Ferrand and Süntel and none at Sionne. These inequalities may simply be due to differences in sampling sizes. No clonal group spanned more than one locality: every set of identical genotypes was confined to a single stand. Clonal groups were also overwhelmingly restricted to the twisted morphotype (70 of 74 groups), with a single wild-type-only group (in the Süntel) and three mixed groups containing both a twisted and a wild-type tree (two at Verzy, one at Saint-Gengoux-de-Scissé).

At Verzy, the 52 clonal groups showed a strongly bimodal spatial spread (Figure 6). The majority (36 groups, 69%) had all members within 25 m of one another (median maximum within-group distance = 6.7 m); two groups (4%) fell between 25 and 100 m; and the remaining 14 groups (27%) comprised trees separated by more than 100 m, up to 570 m across the sampled stand. Given the very low probability of identity of the panel (P(ID) ≈ 10⁻¹⁶), these distant identical genotypes are unlikely to represent chance genotype matches. The 20 clonal groups in Saint-Gengoux-de-Scissé were all compact, with each group’s members located within 9.2 m of each other (median maximum within-group distance = 3.6 m). With the 208 trees spread over a stand of 269 × 839 m, groups separated by more than 100 m, as observed at Verzy, would have been detectable.

**Figure 6.**
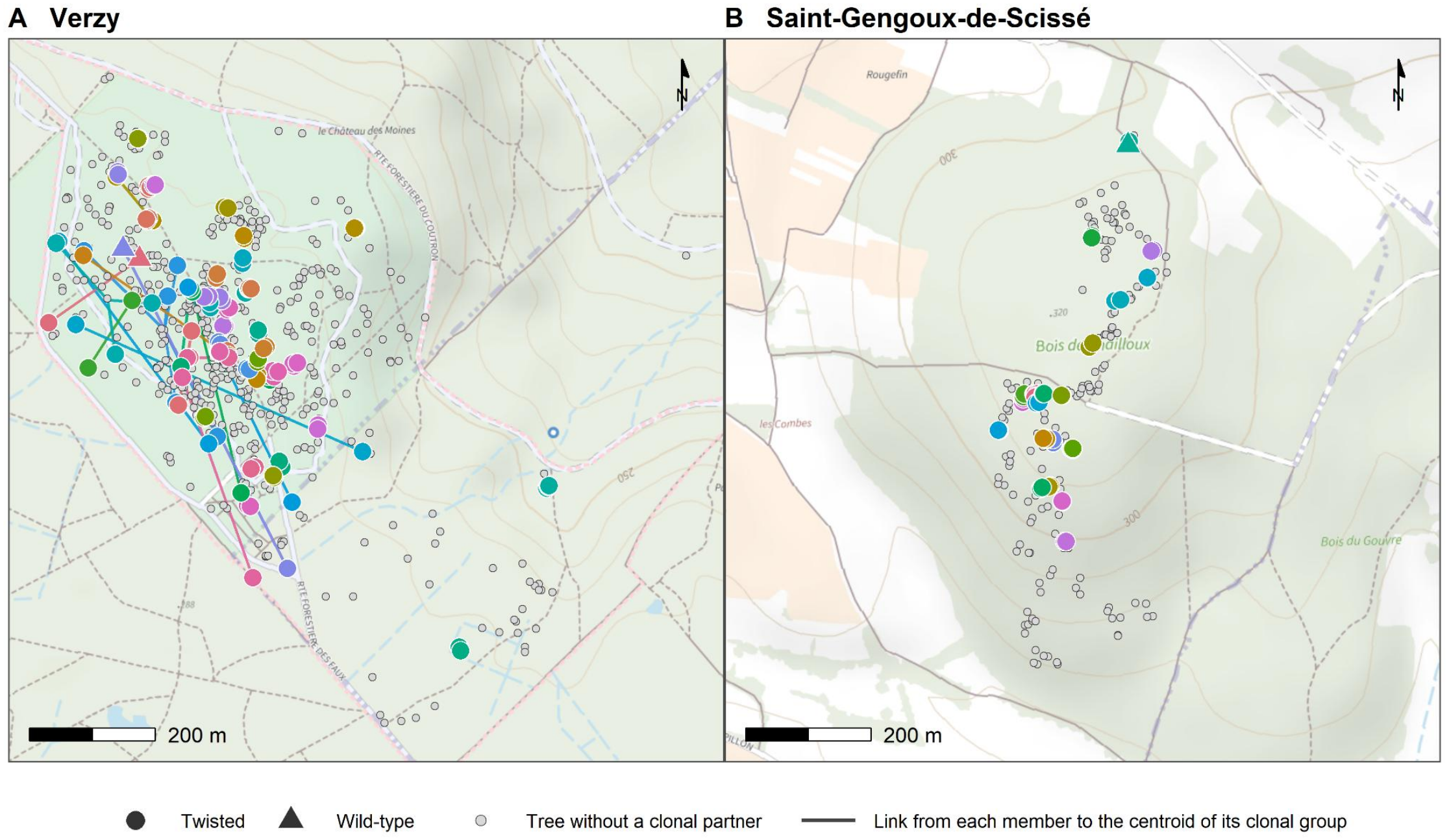
Spatial distribution of clonal groups at Verzy (A) and Saint-Gengoux-de-Scissé (B). Spatial distribution based on the 40-SNP genotypes. Grey dots indicate trees with a unique multi-locus genotype and coloured dots indicate trees belonging to a clonal group, i.e. sharing an identical multi-locus genotype; colour variations on the dots have been added to make the figure easier to read, and the coloured segments link the members of a same group. Point shape indicates morphotype (circle: twisted/mutant; triangle: common/wild-type).

## 4. Discussion

### 4.1. No evidence of genetic differentiation: twisted beeches do not form a distinct lineage

Our SNP data provide no support for the hypothesis that the twisted beech constitutes a genetically distinct lineage. At all three nested levels examined, twisted and wild beech individuals were fully intermingled in principal-component space, and the morphotype-based differentiation was negligible, an order of magnitude lower than the differentiation among localities and close to zero across individual loci. Consistently, per-individual heterozygosity formed a single continuous distribution with no bimodality and no offset between morphotypes. Most importantly, parentage analysis identified several full-sib families containing both twisted and wild-type trees, indicating that the two morphotypes can occur among offspring of the same parental pair. If twisted beeches constituted a distinct genetic lineage, the occurrence of both morphotypes within full-sib families would imply hybridization between the two lineages. The absence of genetically detectable hybrids therefore argues against this interpretation.

These results are consistent with the conclusions drawn from the first genetic survey of the variety, which found the twisted and wild forms of Verzy, Süntel and Dalby-Söderskogs to be indistinguishable at twelve allozyme loci and structured geographically rather than by morphotype (Démesure et al., 1995). This conclusion is restricted to the variation captured by the SNP panel, which was designed to assess population structure and multilocus identity rather than to exhaustively sample genomic variation. In particular, variants that are rare or fixed within the twisted morphotype could not be captured by the ascertainment scheme. However, the panel was sufficiently informative to detect geographic structure among sampling localities and to identify repeated multilocus genotypes, indicating that it captured substantial genetic variation. The two questions addressed in this study are logically independent: a genetically distinct lineage could in principle have been propagated vegetatively by human beings. Our data answer both in the negative, so that compound scenario does not arise.

### 4.2. Weak genetic differentiation among localities, none between morphotypes

The only detectable genetic structure in our data was geographic. Combining locality and morphotype into a single grouping factor did not increase differentiation beyond that explained by locality alone, confirming that the morphotype contributes no resolvable structure at any level whereas geographic origin does. This differentiation remained low, as expected for European beeches (Modica et al., 2024). *Fagus sylvatica* is a wind-pollinated, outcrossing tree with extensive pollen- and seed-mediated gene flow, and typically shows only weak differentiation among stands at neutral markers (Démesure et al., 1995). The among-locality *F*_ST_ we recover is therefore consistent with the background population structure of the species, and provides a useful scale of reference: even against this already low level of geographic differentiation, the phenotypic signal is effectively null. Twisted and wild beech trees growing side by side are genetically closer to one another than are wild beech trees from different localities, reinforcing the conclusion that the twisted morphotype does not correspond to any genetic subdivision of the species.

### 4.3. Clonality and fine-scale genetic structure

The 74 clonal groups detected were almost entirely confined to the twisted morphotype, and were concentrated in the two densest stands, Verzy and Saint-Gengoux-de-Scissé. At Verzy, most clonal groups were tightly clustered in space (69% within 25 m, median maximum spread 6.7 m). This is the spatial signature expected from short-distance vegetative layering, in which low branches of a twisted tree root on contact with the ground and give rise to genetically identical stems a few metres from the mother tree.

No clonal group spanned more than one locality: every set of identical genotypes was confined to a single stand. This absence of shared clones between sites is the most direct evidence against the monastic hypothesis in its strongest form, namely the deliberate diffusion of a founder genotype from one religious site to another. If monastic communities had propagated and transported a few twisted individuals throughout their network of abbeys, identical or near-identical genotypes would be expected to recur among the historically associated stands. Interestingly, a minority of clonal groups at Verzy (14 groups spread over more than 100 m, up to 570 m) exceeds the scale at which a low branch can root on contact with the ground, and is more plausibly explained by human-mediated movement of clonal material within the site. However, as no size or age data were recorded for the sampled trees, we cannot determine whether these transfers date back to the monastic occupation of the site or belong to recent forest management practices. In contrast, no such groups were found at Saint-Gengoux-de-Scissé, where all clonal groups fell within 9.2 m although the stand is large enough for distant pairs to have been detected.

The fine-scale spatial genetic structure at Verzy was likewise uninformative of any special organisation of the twisted trees. Isolation-by-distance was very weak overall, and was essentially identical when computed separately on the twisted and the wild beech subsets. Twisted and wild beech trees growing at Verzy thus share the same, very weak fine-scale spatial genetic structure, with no indication that the twisted individuals are spatially organised differently from the wild beech trees among which they grow.

### 4.4. Natural layering alone cannot explain the dense twisted stands

The clonal component of the stands combines two processes acting at different scales: natural layering, which accounts for the tight clusters of identical genotypes a few metres apart, and, for the small number of widely separated groups, human movement of clonal material within the stand. Neither process operated across localities: clonal genotypes were not shared between sites, and thus neither provides evidence for the diffusion of a founder genotype among separate monastic sites. Natural layering contributes to the density of twisted beeches on the stands, but only modestly. Beyond one representative per clonal group clone members made up 66 of the 571 trees sampled at Verzy (12%) and 31 of the 208 sampled at Saint-Gengoux-de-Scissé (15%): most twisted trees are therefore distinct genotypes resulting from sexual reproduction. Because the twisted morphotype is genetically determined and heritable, as shown by the recurrence of twisted seedlings among open-pollinated progeny (Thiébaut et al., 1998), natural layering can only amplify a concentration of twisted trees that already exists. These events also seem to have been amplified by human-mediated movement only in the Verzy stand. The striking local abundance of twisted beeches at these two sites, and their near-absence elsewhere, therefore implies locally elevated frequencies of the underlying mutation rather than the vegetative multiplication of a few founders; otherwise, dense twisted groves would be expected throughout the range of the species rather than at these few sites.

## 5. Conclusion and perspectives

Using a 40-SNP panel developed specifically for this study, we addressed two long-standing questions about the twisted beech that had remained beyond the resolution of earlier allozyme data. Neither receives the answer that the historical literature had sometimes suggested. The twisted morphotype does not form a genetically distinct lineage. This pattern is consistent with the twisted architecture arising within otherwise genetically diverse beech backgrounds through genetic changes (either germline or somatic) or through epigenetic mechanisms, rather than reflecting lineage-level divergence. Clonality is real but almost exclusively local, matching the spatial signature of natural layering. A small number of clonal groups at Verzy nevertheless extends over hundreds of metres, beyond the reach of natural layering, and most plausibly reflects human movement of plant material within the stand. No clonal genotype is shared between localities, an observation most directly at odds with deliberate monastic diffusion of a few founder trees between religious sites. This shifts the central question from the distribution of the morphotype to its origin: identifying the causal (epi)mutation(s) underlying the twisted architecture, most plausibly within developmental pathways governing gravitropism, hormone distribution or vascular organisation, as described for contorted morphotypes in other tree species (Zheng et al., 2018). Whether the expression of this trait is further modulated by environmental or developmental factors, as suggested by its variable expressivity and by the reversion of individual branches, remains an open question.

## Acknowledgements

We thank Célia Gobeaut and Xavier Rousset (ONF) for their logistic support during the initial stages of the project. The authors gratefully acknowledge the PGTB facility (https://doi.org/10.15454/1.5572396583599417E12) for its technical support and assistance. We thank Pauline Garnier-Géré for her help with ViClust and Laure Dubois for performing the DNA extractions. For their help in tree sampling we thank: in Saint-Gengoux-de-Scissé, Romain Gaiffe and his ONF team. in Auvergne, Jérôme Salse; in Verzy, Stéphane Maury, Catherine Bodénès, Hadi Quesneville, Joelle Amselem and the local ONF team; in the Süntel Mountains (Germany), Gerhard Dönig, Michael Meier, Traud Winkelmann.

## Author contribution

- Conceptualisation: CP, LD, NB
- Funding acquisition: CP, JBi
- Data curation and formal analysis: JBo, LD, ILK
- Investigation (data production): EG, LD, LP
- Resources (sampling): GLP, IS, ILK, CL, BM, SDP, DR, LO, ML
- Supervision: CP, LD
- Writing – original draft: JBo
- Writing – review and editing: All authors.

## Data, scripts, code, supplementary information availability and use of AIg

The genotypes at the 40 SNPs, the description of the SNP panel, the list of sampled individuals with their metadata and coordinates, and the reference genome used for SNP discovery are available on Recherche Data Gouv (https://doi.org/). The scripts used for the analyses presented in this article are available at XXXX (https://doi.org/). Generative AI tools were used primarily to assist with grammatical and syntactic corrections of the manuscript, and to audit and revise parts of the analysis code and facilitate its documentation. All scientific content, analyses, interpretations and conclusions remain the responsibility of the authors.

