## Supporting information for "Twisted beech (*Fagus sylvatica* L. var. *tortuosa* Pépin) does not form a distinct genetic lineage and shows no evidence of inter-site clonal propagation"

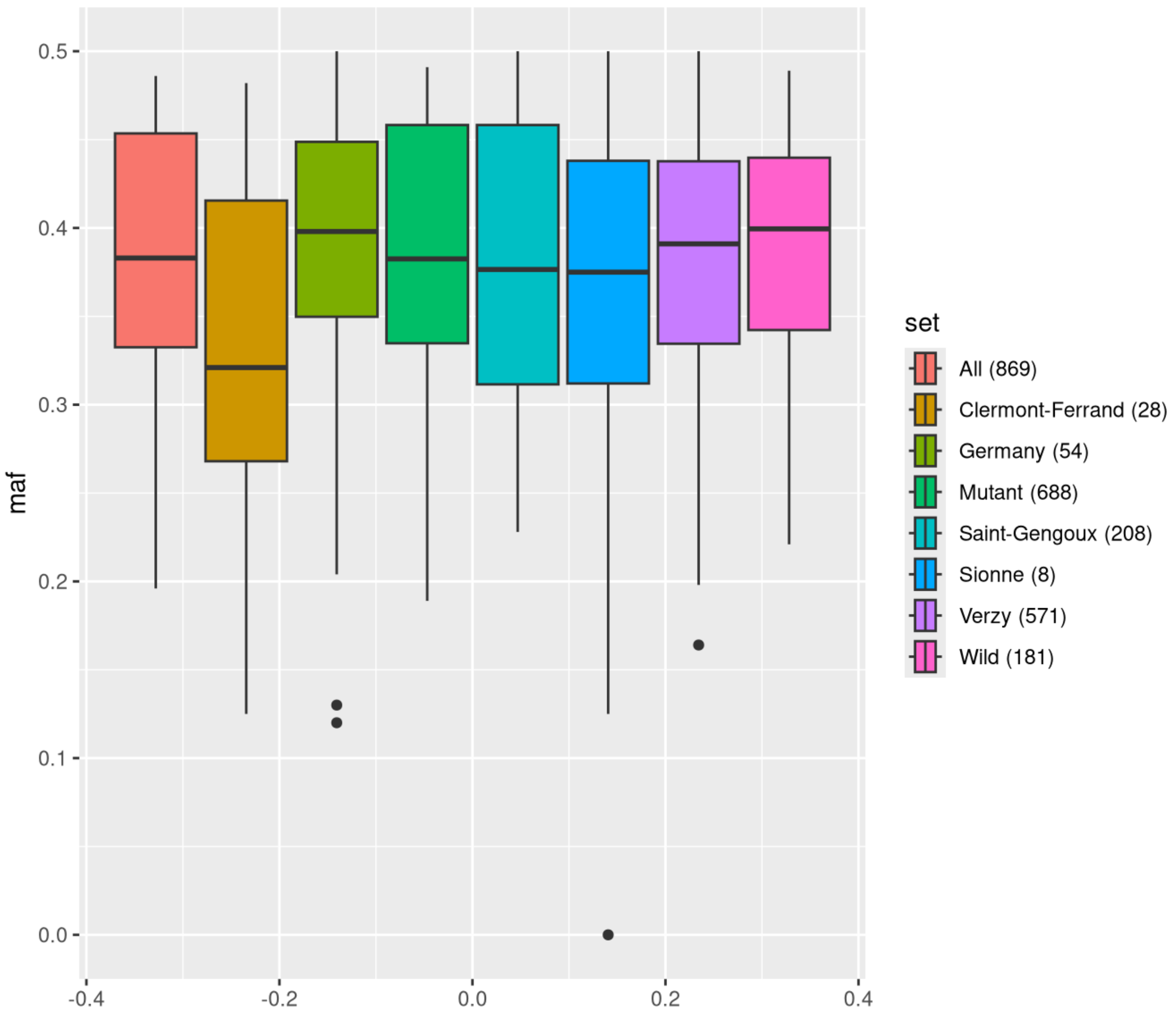


**Figure S1. Minor allele frequency distribution of the 40 SNPs across localities and phenotypes.**
Boxplots of the minor allele frequency (MAF) of the 40 SNPs of the final panel, computed separately for the complete dataset, for each of the five sampling localities, and for each of the two phenotypic classes (twisted and wild-type). Sample sizes are given in parentheses in the caption.

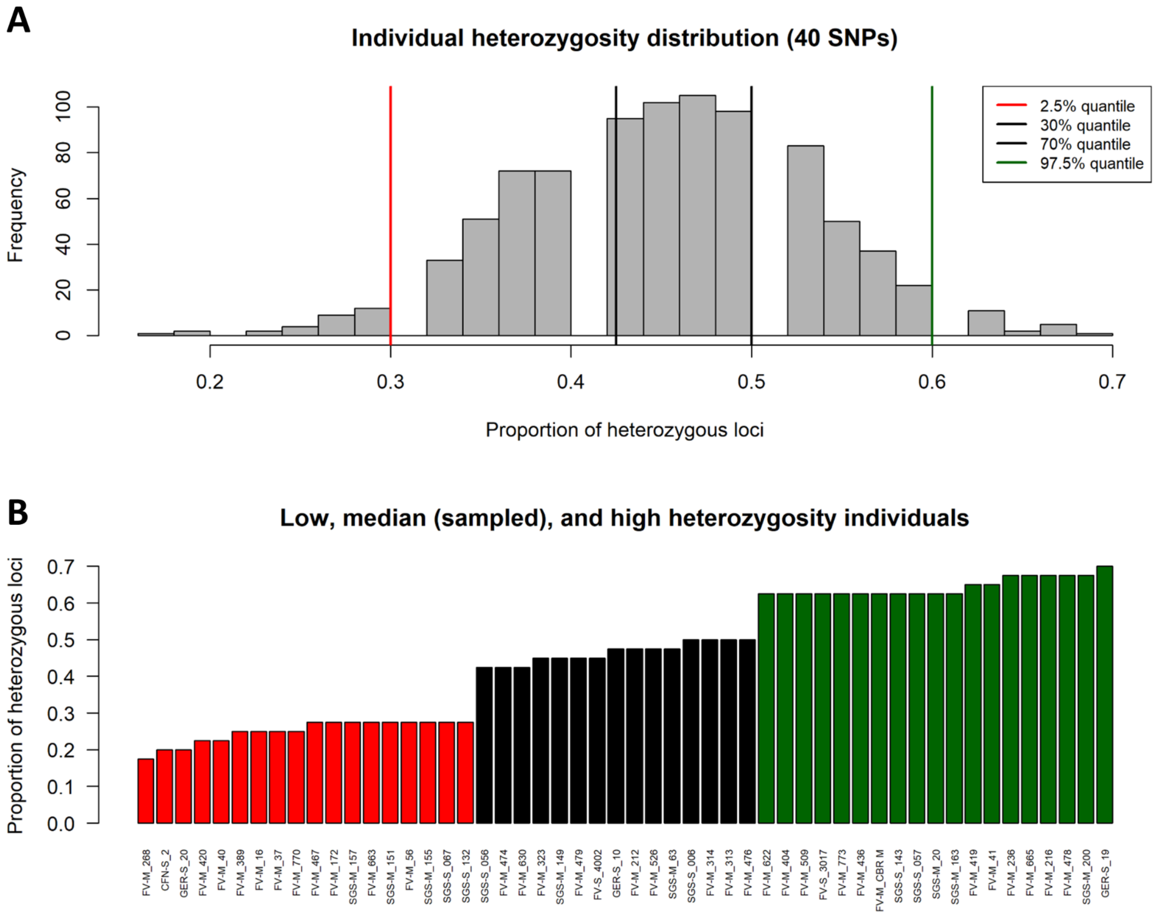



**Figure S2. Distribution of individual heterozygosity across the 40 SNPs.**

**A**. histogram of the proportion of heterozygous loci per individual, computed over the 40 SNPs of the genotyping panel. Vertical lines indicate the 2.5% (red), 30% and 70% (black) and 97.5% (green) quantiles of the distribution.

**B.** barplot of the individuals falling below the 2.5% quantile (red), of a random sample of 15 individuals drawn from the interquantile range 30-70% (black), and of the individuals exceeding the 97.5% quantile (green), each bar being labelled with the individual identifier. The distribution is unimodal and continuous, and both tails contain twisted mutants and wild-type beech individuals originating from several localities.

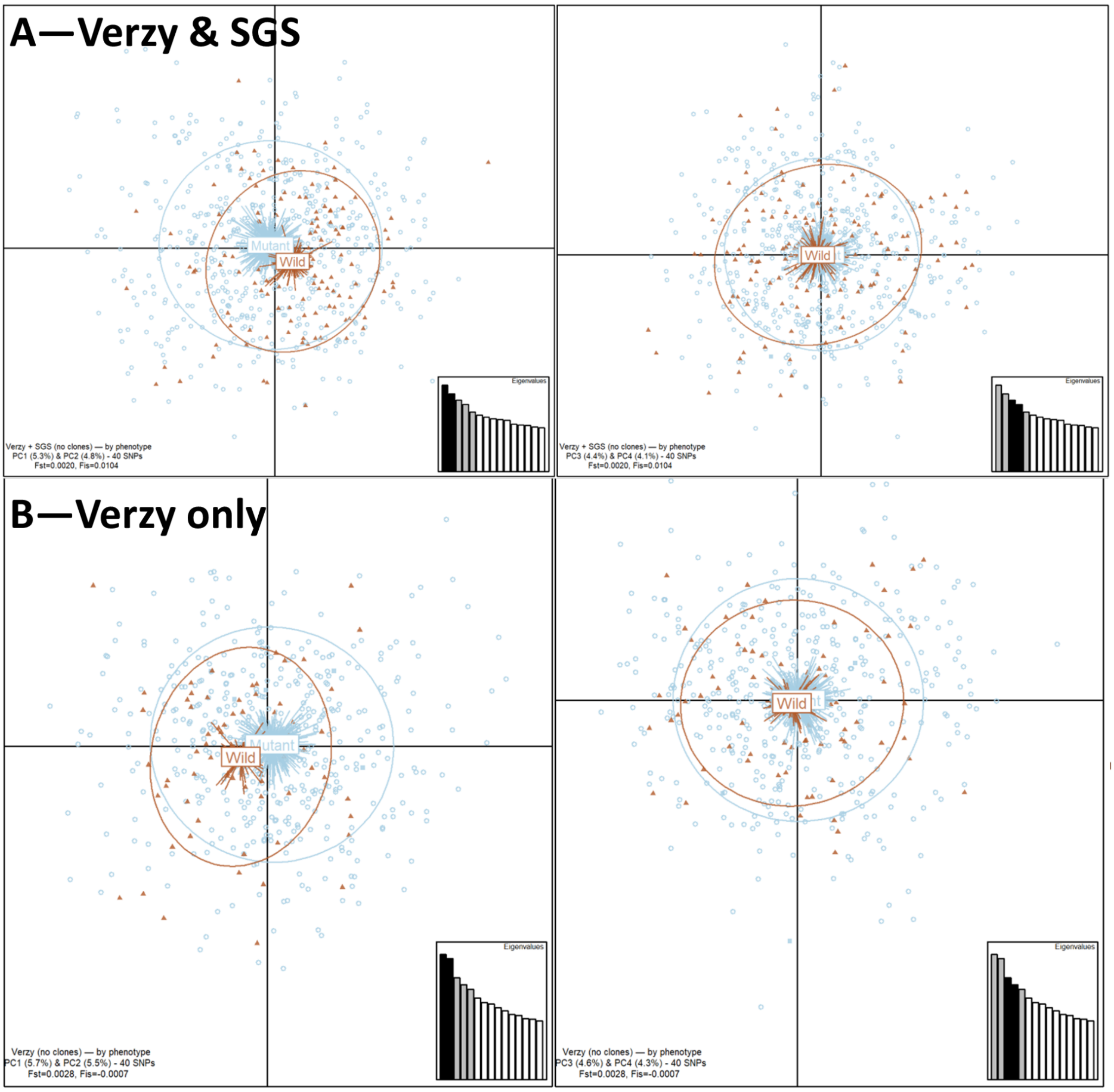



**Figure S3. Principal-component analysis across both phenotypes for Verzy and Saint-Gengoux-de-Scissé (SGS).**

Projection of individuals on principal components 1-2, and 3-4. Individuals are coloured by phenotype (twisted mutant, wild-type). Ellipses link individuals of a same group to their centroid; the inset barplots show the eigenvalues of the corresponding principal components, with the plotted axes highlighted.

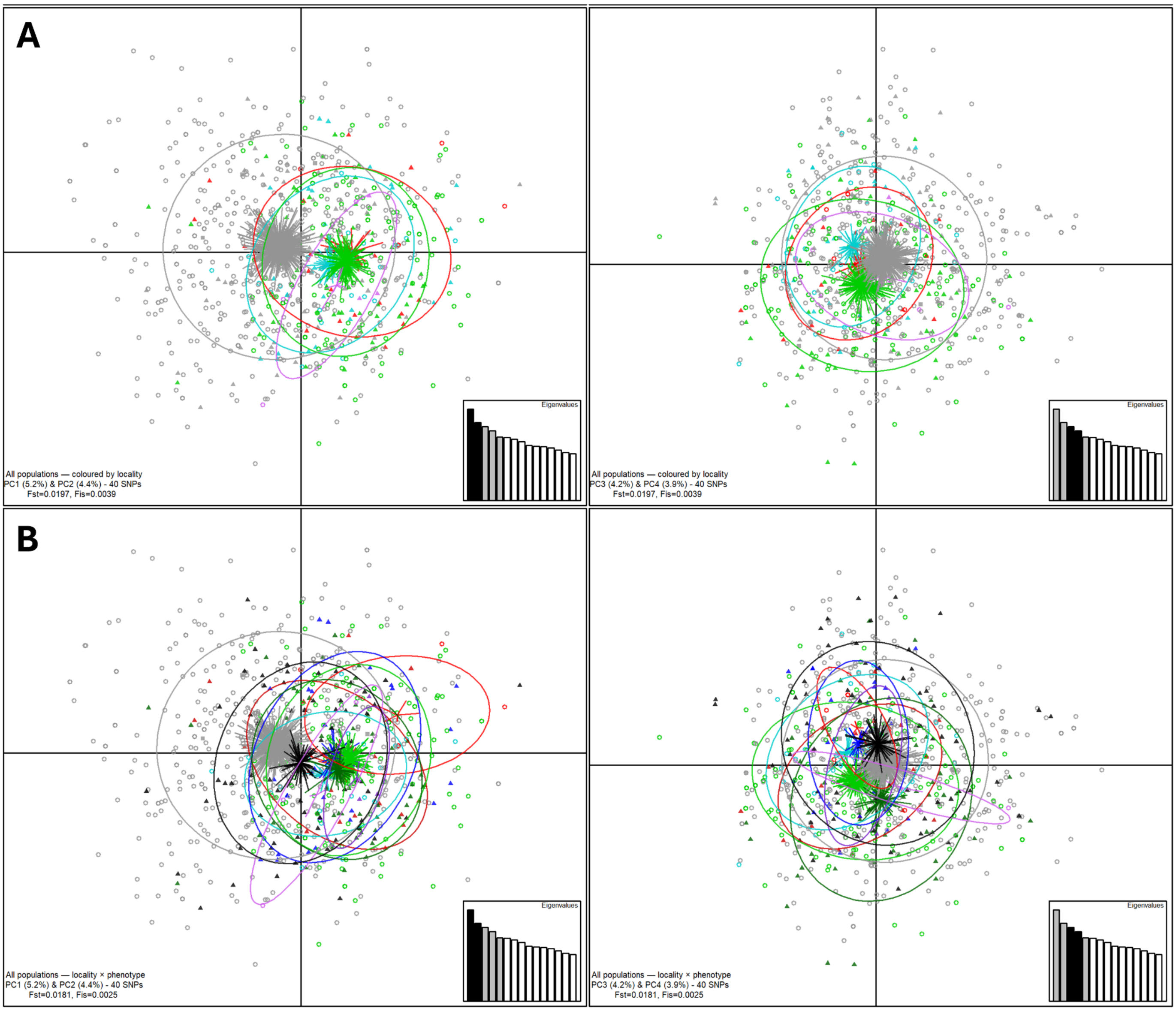


**Figure S4. Principal-component analysis across all populations and both phenotypes (twisted mutant and wild-type). Projection of individuals on principal components 1-2 (left panels) and principal components 3-4 (right panels).**

**A. Individuals coloured by sampling locality. B. Individuals coloured by the locality x phenotype combination.** Ellipses link individuals of a same group to their centroid; the inset barplots show the eigenvalues of the corresponding principal components, with the plotted axes highlighted. Analyses include all replicate-filtered individuals.

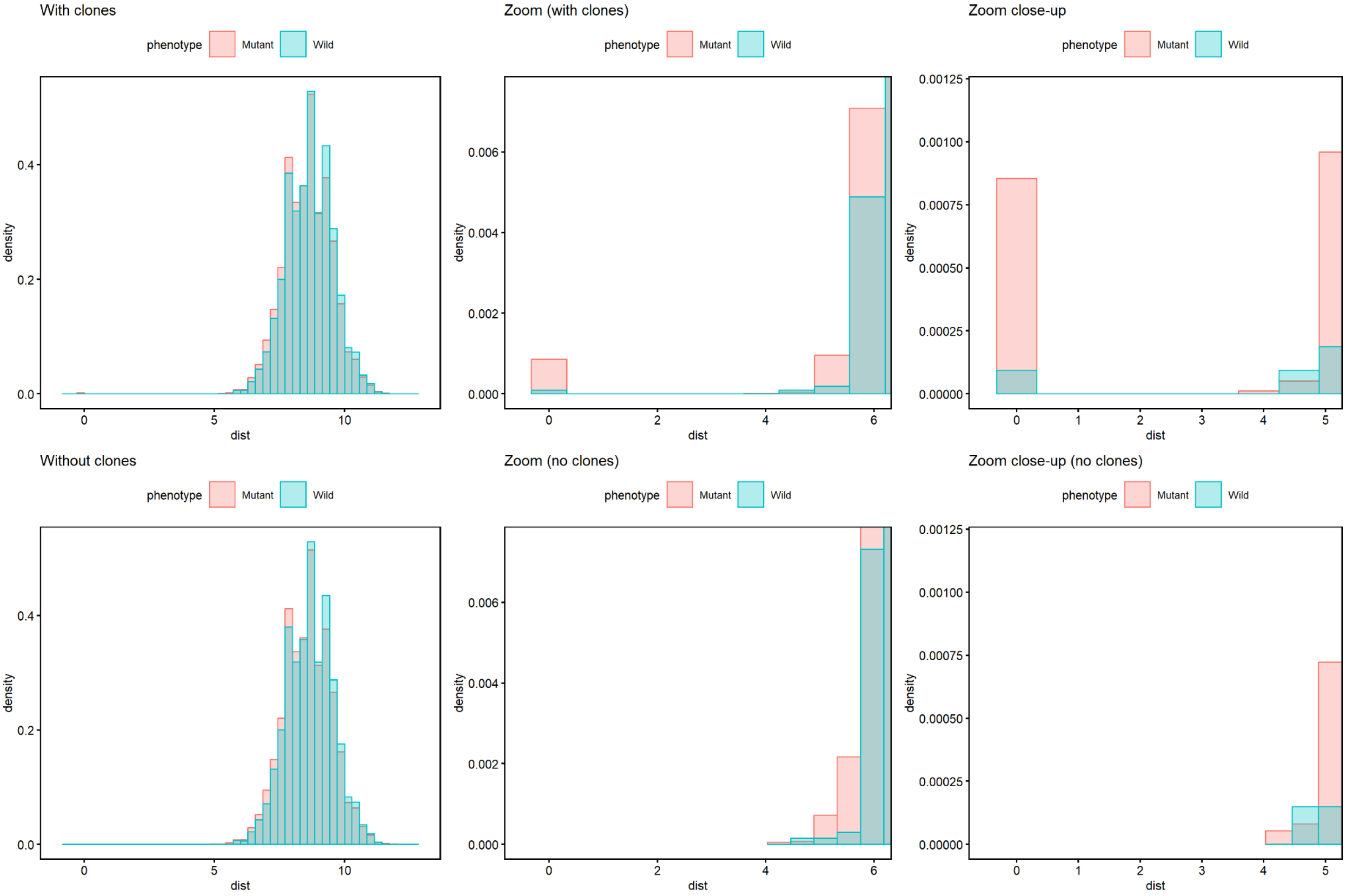


**Figure S5. Distribution of pairwise genetic distances within each phenotypic class.**
Histograms of the pairwise raw allele-counting genetic distances computed separately among twisted (mutant) and among wild-type (wild) beech individuals, expressed as densities. Upper row, from left to right: complete dataset, and two successive magnifications of the low-distance region. Lower row: same three panels after exclusion of clones. The cluster of near-zero distances present in the mutant subset of the upper row, and absent after clone removal, corresponds to individuals sharing identical multi-locus genotypes.

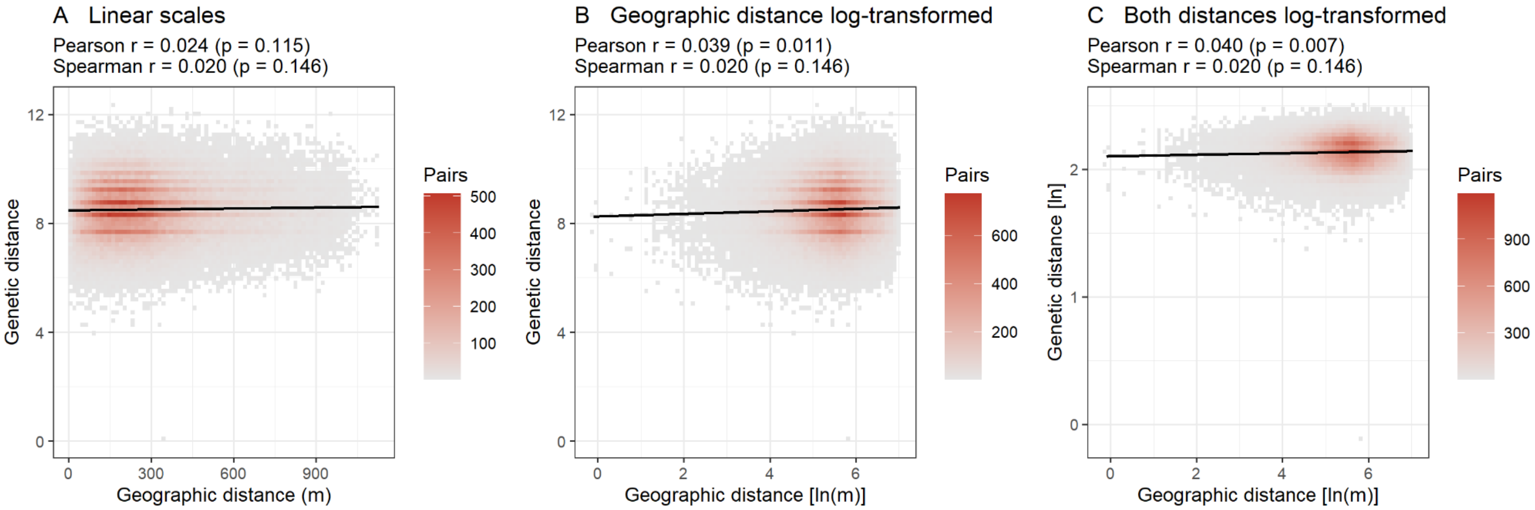


**Figure S6. Isolation by distance at Verzy (all trees, clones excluded).**

Relationship between pairwise genetic distance and pairwise geographic distance among the 505 Verzy trees for which both a genotype and GPS coordinates are available, clones excluded. **A**, both distances on their linear scale; **B**, geographic distance log-transformed; **C**, both distances log-transformed. Colour intensity gives the number of tree pairs in each cell of a two-dimensional grid (grey to red for increasing numbers of pairs), and the black line is the linear regression. Geographic distances were computed from the Lambert 93 coordinates of the trees; the two pairs of trees sharing the same rounded coordinates were given a log-distance of −0.1. Pearson and Spearman Mantel correlation coefficients and their permutation-based p-values (999 permutations) are given above each panel.

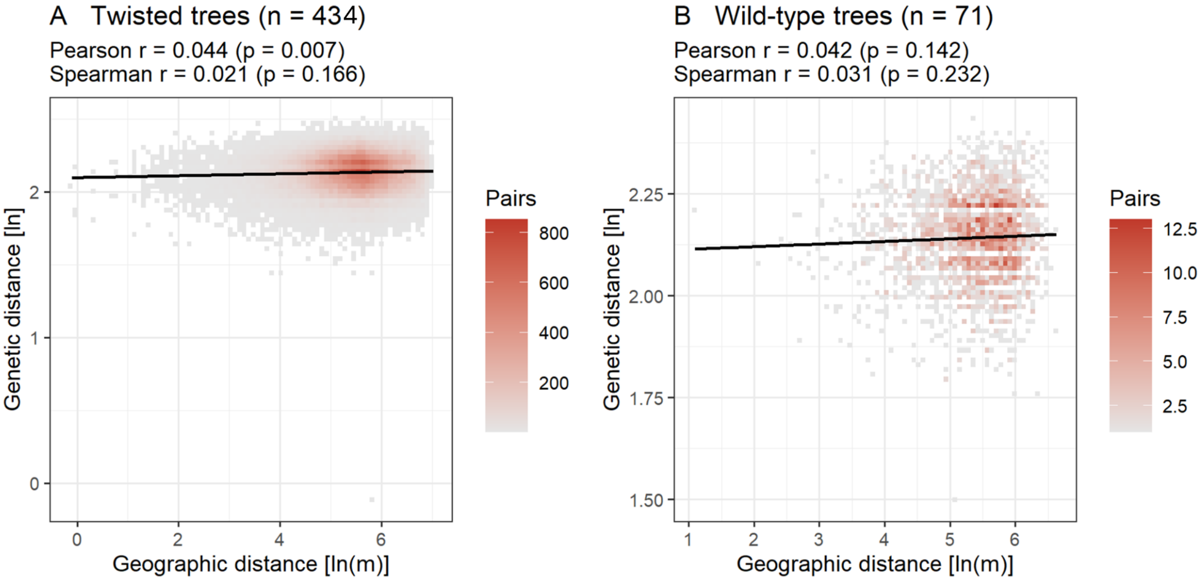


**Figure S7. Isolation by distance at Verzy, per morphotype.**

Relationship between pairwise genetic distance and pairwise geographic distance, both log-transformed, computed separately among the 434 twisted trees (**A**; 93,961 pairs) and the 71 wild-type trees (**B**; 2,485 pairs) of Verzy, clones excluded. Pearson and Spearman Mantel correlation coefficients, computed on all trees of each morphotype, and their permutation-based p-values (999 permutations) are given above each panel. Other conventions as in Figure S6.
